# Epigenomic organization of specialized metabolism in *Catharanthus roseus*

**DOI:** 10.64898/2026.12.03.771162

**Authors:** Moonia Ammari, Linkan Dash, Mark Zander

**Affiliations:** Waksman Institute of Microbiology, Department of Plant Biology, Rutgers, The State University of New Jersey, Piscataway, NJ 08854, USA

## Abstract

Medicinal plants are a rich source of structurally diverse and biologically active specialized metabolites, many of which have significant therapeutic and pharmaceutical value. Despite substantial advances in deciphering the genetic architecture of specialized metabolism in medicinal plants, the chromatin landscape underlying its regulation remains largely unexplored. Here, we establish a comprehensive leaf chromatin atlas of the medicinal plant *Catharanthus roseus* by profiling four major histone modifications (H3K9ac, H3K27ac, H3K4me3, and H3K27me3) and the histone variant H2A.Z using PHILO ChIP-seq. Integrative epigenomic analyses revealed a complex chromatin landscape characterized by the spatial organization of distinct chromatin states, exceptionally large H3K27me3 domains spanning up to 180 kb, and widespread coexistence of active and repressive histone marks. Interrogation of the chromatin landscape underlying monoterpenoid indole alkaloid (MIA) biosynthesis revealed predominantly permissive chromatin environments at biosynthetic genes. Among the MIA-pathway transcription factor (TF) genes, the two major gene clusters, *ORCA* (*OCTADECANOID-DERIVATIVE RESPONSIVE CATHARANTHUS AP2-DOMAIN*) and *BIS* (*bHLH IRIDOID SYNTHESIS*), exhibited pronounced H3K27me3 enrichment, suggesting that PRC2 (Polycomb repressive complex 2)-mediated repression contributes to restricting the expression of these key metabolic regulators to specific cell types. Collectively, our study provides a valuable epigenomic resource for the medicinal plant research community, uncovers fundamental features of chromatin organization in *Catharanthus*, and identifies PRC2-mediated repression as a potential regulatory layer governing the cellular compartmentalization of specialized metabolism.

## INTRODUCTION

The regulation of gene expression in plants is closely associated with the organization and modification of chromatin (Deal et al., 2011; Sequeira-Mendes et al., 2014). Histone post-translational modifications (PTMs) and histone variants contribute to the establishment of distinct chromatin environments that influence transcriptional activity, developmental programs, and responses to environmental stimuli (Lämke et al., 2017; Foroozani et al., 2022; Le et al., 2025). Genome-wide studies in model plants, particularly *Arabidopsis thaliana*, have revealed characteristic associations between histone PTMs and transcriptional states (Roudier et al., 2011; Le, Simmons and Zhong, 2025). For example, H3K4me3 and histone acetylation marks such as H3K9ac and H3K27ac are generally enriched near transcription start sites (TSSs) and in the 5′ regions of actively transcribed genes bodies, whereas H3K27me3 is associated with genes that are transcriptionally repressed by PRC2 (Roudier et al., 2011, Du et al., 2013). In addition to histone PTMs, histone variants have emerged as critical components of plant chromatin, exemplified by H2A.Z, which functions as a transcriptional buffer and can confer environmental responsiveness on genes (Deal and Henikoff, 2011; Coleman-Derr et al., 2012; Foroozani et al., 2022). The regulatory layer established by this myriad of histone PTMs and histone variants shapes the chromatin environment in which gene regulation takes place (Le, Simmons and Zhong, 2025). With the development of genome-wide chromatin profiling approaches, such as ChIP-seq (chromatin immunoprecipitation followed by sequencing), these chromatin environments can now be systematically characterized (Fu et al., 2022).

The resulting epigenomic datasets serve as valuable community resources, enabling researchers to interrogate the chromatin features associated with genes and regulatory regions underlying diverse biological processes and traits. For humans and several non-plant model organisms, these epigenome atlases have been generated at a large scale. The ENCODE (Encyclopedia of DNA Elements) project systematically annotated functional elements in the human and mouse genomes and the NIH Roadmap Epigenomics Project extended this work by integrating 111 reference human epigenomes and mapping chromatin states across diverse cell and tissue types (Bernstein et al., 2010; An integrated encyclopedia of DNA elements in the human genome, 2012; Yue et al., 2014). Comparable efforts include modENCODE in *Drosophila melanogaster* and *Caenorhabditis elegans* and DANIO-CODE in zebrafish (Gerstein et al., 2010; Roy et al., 2010; Baranasic et al., 2022). In plants, epigenome atlases even at a much smaller scale remain concentrated in a small number of species, including *Arabidopsis thaliana* and major crops such as tomato and maize (MaizeCODE) (Fu et al., 2022; An et al., 2024; Cahn et al., 2024). More recently, atlas-level epigenome profiling efforts have been extended to non-model plant species, including *Cannabis sativa* (Conneely et al., 2024).

Nevertheless, given the enormous diversity of the plant kingdom, the availability of epigenomic datasets remains remarkably limited, particularly for medicinal plants. Humans have used plants for medicinal purposes to maintain physical and mental health for more than 30,000 years (Davis et al., 2024). Approximately 50,000 plant species are used in medicine worldwide, producing a remarkable diversity of specialized metabolites, many of which are used in traditional medicine or have been clinically established as therapeutic agents or drug precursors (Davis and Choisy, 2024). Considering their immense pharmacological importance, it is surprising that the chromatin landscapes of medicinal plants and the chromatin-based regulatory mechanisms governing the biosynthesis of their specialized metabolites remain largely unexplored.

The medicinal plant *Catharanthus roseus* (Madagascar periwinkle) is an important model for studying plant specialized metabolism due to its ability to produce a diverse array of MIAs (van Der Heijden et al., 2004). MIA biosynthesis involves a complex network of enzymatic reactions that are spatially compartmentalized across multiple specialized cell types, including internal phloem-associated parenchyma (IPAP) cells, epidermal cells, and idioblasts, as well as distinct subcellular compartments (Li et al., 2023; Li et al., 2025; Li et al., 2026). Considerable progress has been made in identifying biosynthetic enzymes and TFs controlling MIA biosynthesis (Zhang et al., 2011; Schweizer et al., 2018; Colinas et al., 2021; Li *et al*., 2023; Xu et al., 2023; Hwang et al., 2025). An intriguing feature of specialized metabolic pathways is that genes encoding successive biosynthetic reactions can be physically clustered within plant genomes, forming biosynthetic gene clusters (BGCs) (Nützmann et al., 2016; Liu et al., 2020; Cawood et al., 2025). Initially characterized extensively in microorganisms, BGCs have now been identified across diverse plant species (Cawood and Ton, 2025). In *Arabidopsis*, the thalianol and marneral triterpenoid clusters have provided important insights into the epigenomic regulation of specialized metabolism, including roles for histone marks such as H3K27me3, the histone variant H2A.Z as well as the root-specific presence of multiple accessible chromatin regions combined with changes in 3D chromatin architecture (Yu et al., 2016; Nützmann et al., 2020; Zhao et al., 2022). However, the extent to which similar chromatin features are associated with specialized metabolic genes in other plant species remains unclear.

Here, we established a comprehensive genome-wide leaf chromatin atlas of *Catharanthus roseus* by profiling four major histone modifications (H3K4me3, H3K27me3, H3K9ac, and H3K27ac) and the histone variant H2A.Z. By integrating these chromatin profiles with transcriptomic information, we defined combinatorial chromatin states and uncovered distinct organizational principles of active and repressive chromatin environments. We further investigated the chromatin architecture underlying MIA biosynthesis, with particular emphasis on the chromatin organization of BGCs and TF gene clusters. Our findings reveal considerable heterogeneity in the chromatin landscape of biosynthetic gene clusters and highlight a potential role for PRC2-mediated repression in the cell type-specific regulation of MIA biosynthesis. Collectively, our study establishes a foundational epigenomic resource for the *Catharanthus* research community and provides new insights into the chromatin-based regulation of specialized metabolism in medicinal plants.

## MATERIALS AND METHODS

### Genetic material and growth conditions

Madagascar periwinkle (*Catharanthus roseus*) seeds were obtained from CZ Grain. Leaf tissue from 8-week-old *Catharanthus* plants was used for all experiments. Plants were grown under long-day conditions (16 h light/8 h dark). For ChIP-seq assays, leaf tissue was collected and immediately subjected to crosslinking, whereas for RNA-seq, leaf tissue was collected and immediately flash-frozen in liquid nitrogen.

### PHILO ChIP-seq

PHILO ChIP-seq was carried out with 0.3g *Catharanthus* leaf tissue per replicate (Choudhary et al., 2024). Chromatin from each replicate was equally split into the respective IP samples (H3K9ac, H3K27ac, H3K4me3, H3K27me3, H2A.Z, and IgG). The following antibodies were used in our study: anti-H3K9ac (#39137, Active Motif), anti-H3K27ac (#39133, Active Motif), anti-H3K27me3 (#39155, Active Motif), anti-H3K4me3 (#04-475, Millipore Sigma), anti-H2A.Z (#39647, Active Motif). IPs with IgG (#015-000-003, Jackson ImmunoResearch) served as a control. Immunoprecipitations (IPs) were carried out in PCR 8-tube strips and for each IP, 10 μl of Dynabeads Protein A (ThermoFisher Scientific) were used. Chromatin was fragmented by sonication (30 cycles; 30 sec on, 30 sec off) using a Bioruptor Plus (Hologic Diagenode).

### RNA-seq

Total RNA was extracted from 8-week-old *Catharanthus* leaves using the RNeasy Plant Mini Kit (Qiagen). Strand-specific cDNA libraries were prepared using the TruSeq Stranded mRNA Library Prep Kit (Illumina) according to the manufacturer’s instructions. RNA-seq and ChIP-seq libraries were sequenced by Admera Health on an Illumina NovaSeq X Series platform using a 10B flow cell, generating 2 × 150 bp paired-end reads.

### ChIP-seq analysis

ChIP-seq reads for H3K9ac, H3K27ac, H3K4me3, H3K27me3 and the histone variant H2A.Z from *Catharanthus roseus* shoot tissue grown under control conditions were aligned to the *C. roseus* reference genome (CRO v3; cro_v3.asm.fa) using Bowtie2 v2.4.1 (Langmead, 2010; Langmead et al., 2012). Alignments were coordinate-sorted and indexed with SAMtools v1.24 (Li et al., 2009). Data quality was assessed from alignment statistics, the number of histone-enriched domains detected, and the fraction of reads in peaks (FRiP). Histone-enriched domains were identified with EPIC2 v0.0.54 (Stovner et al., 2019), analyzing each biological replicate independently against shoot IgG replicate 1. FRiP scores were calculated for each replicate as the proportion of primary mapped alignments that overlapped significant EPIC2 domains (FDR ≤ 0.05 and positive log_₂_ fold-change), using SAMtools v1.24 and BEDTools v2.31.1 (Quinlan et al., 2010). An alignment was counted once even if it overlapped several domains. Replicates were merged for the genome-wide enrichment analyses and analyzed separately for gene-level quantification. Enriched regions were annotated with ChIPseeker v1.42.0 (Yu et al., 2015) using the CRO v3 gene annotation (cro_v3.gene_models.gff3). The categories were promoters, untranslated regions, exons, introns, downstream regions and distal intergenic regions. Promoter-associated enrichment was also examined using windows of 500 bp, 3 kb and 5 kb upstream of transcription start sites (TSSs). Genome-wide enrichment tracks were generated in bigWig format with deepTools v3.5.6 (Ramirez et al., 2014). For IgG-normalized enrichment, each merged ChIP-seq dataset was compared with shoot IgG replicate 1 using bamCompare with SES normalization. Heatmaps and aggregate profiles were generated with deepTools computeMatrix and plotHeatmap, and further plots were made in Python with Matplotlib v3.11.2 (Hunter 2007). Combinatorial chromatin states were identified with ChromHMM v1.28 (Ernst et al., 2012). The genome-wide profiles of the five marks were binarized into 200 bp bins using IgG as the control. A ten-state model (states E1–E10) was then learned to describe the genome-wide distribution of chromatin states in shoot tissue.

For gene-level quantification, sorted BAM files from each selected replicate were converted to coverage tracks with deepTools bamCoverage v4.1.0, using 5 bp bins, reads extended to 200 bp and no depth normalization. Gene bodies were defined from the CRO v3 annotation as the region from the TSS to the transcription end site (TES), taking the union of all annotated transcripts of each gene. Mean signal per gene was calculated with UCSC bigWigAverageOverBed as mean_0: the summed coverage divided by region length, with uncovered bases counted as zero (Kent et al., 2010). Signal is reported as log_₂_(mean0 + 1). High- and low-H3K27me3 reference were selected from the genes with the highest and lowest H3K27me3 gene-level signal genome-wide. The positive control was *CRO_06G024710*. It lies within a broad H3K27me3 domain, has strong H3K27me3 signal (log_₂_(mean0 + 1) ≈ 6.3), falls in chromatin state E1 and is not expressed (TPM < 1). The negative control was *CRO_05G000670*. It has no H3K27me3 domain (log_₂_(mean0 + 1) ≈ 2.7), is marked by H3K9ac, H3K27ac, H3K4me3 and H2A.Z, falls in state E9 and is highly expressed (log_₂_(TPM + 1) ≈ 6.5; 86th–94th percentile of expressed genes across replicates). Bar plots show the mean of the replicates ± SD, with individual replicates as dots. Heatmaps show each replicate separately. Publicly available H3K27me3 ChIP-seq datasets from *Arabidopsis thaliana* (GEO: GSE122314), *Solanum lycopersicum* (GEO: GSE245525), and *Glycine max* (NGDC-CNCB: CRA048081) were mapped to their respective reference genomes (*Arabidopsis thaliana* TAIR10 genome, *Solanum lycopersicum* M82 v1.3 genome, *Glycine max* Glycine_max_v4.0 reference genome.

### RNA-seq analysis

Paired-end RNA-seq reads from shoot tissue were trimmed with fastp v1.4.0 and aligned to the *C. roseus* CRO v3 genome with STAR v2.7.11b (Dobin et al., 2013; Chen, 2025). STAR was run with default parameters, coordinate-sorted BAM output and per-gene read counting (--quantMode GeneCounts, (unstranded)). Gene-level counts were converted to transcripts per million (TPM) by normalizing to gene length (transcript length from cro_v3.gene_models.gff3) and scaling each library to 1 million. Expression is reported as log_₂_(TPM + 1). Bar plots show the mean of the replicates ± SD, with individual replicates as dots.

## RESULTS

### Generation of a *Catharanthus* chromatin atlas

Comprehensive information about histone modifications and histone variants is currently available primarily for the model plant *Arabidopsis thaliana* and a limited number of crop species, including maize, tomato, soybean, rice (Du et al., 2013; Fu et al., 2022; An et al., 2024; Cahn et al., 2024). To generate a chromatin atlas of the medicinal plant *Catharanthus roseus*, we captured the genome-wide occupancy of four major histone modifications (H3K9ac, H3K27ac, H3K4me3, and H3K27me3) and the histone variant H2A.Z in *Catharanthus roseus* leaves using PHILO ChIP-seq (Figure 1A). H3K9ac, H3K27ac, and H3K4me3 were selected to characterize active chromatin states, and H3K27me3 occupancy was profiled to identify genomic regions associated with PRC2 repression. In addition, we examined the genome-wide distribution of the histone variant H2A.Z, which has been implicated in transcriptional repression and the regulation of environmentally responsive gene expression in plants (Coleman-Derr et al., 2012). Finally, we assessed transcriptomes from the same tissue using RNA-seq.

**Figure 1.**
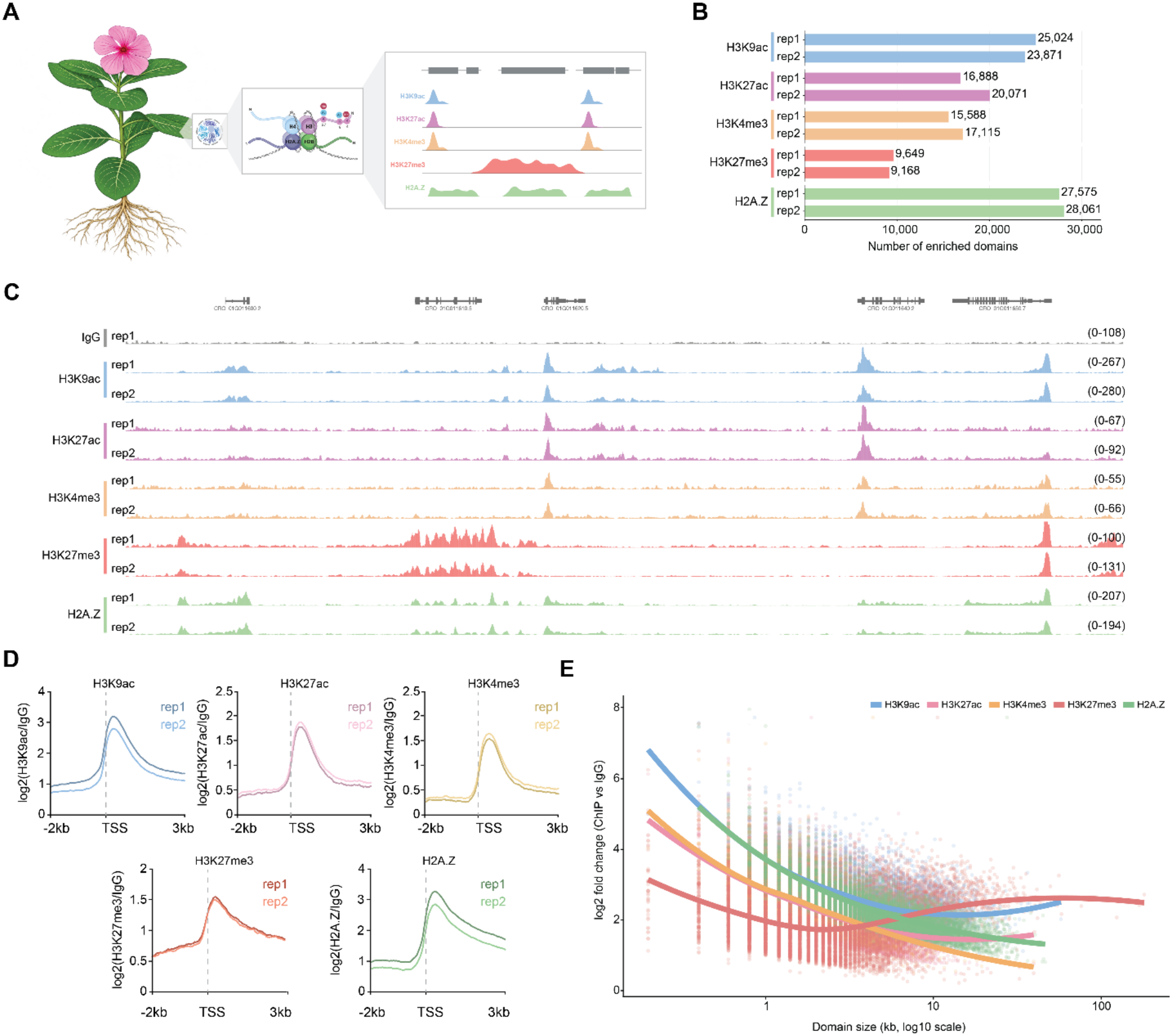
Genome-wide profiling of histone modifications and the histone variant H2A.Z in *Catharanthus roseus*. (**A**) Schematic representation of the chromatin profiling approach used to characterize the epigenomic landscape of *C. roseus* leaves. The genome-wide distribution of four histone modifications (H3K9ac, H3K27ac, H3K4me3, and H3K27me3) and the histone variant H2A.Z was determined using PHILO ChIP-seq. Illustration was created in BioRender. (https://BioRender.com/8otj1p1) (**B**) Number of enriched domains identified for each histone modification and H2A.Z in two independent biological replicates. (**C**) Representative genome browser screenshot illustrates the genomic distribution and reproducibility of histone modification and H2A.Z profiles across biological replicates. Gene models are displayed above the ChIP-seq tracks, and signal ranges are indicated on the right. The IgG control track is shown in gray. TSS, transcription start site. (**D**) Metagene profiles showing the average enrichment of each histone modification and H2A.Z relative to the TSS, spanning 2 kb upstream and 3 kb downstream of the TSS. Enrichment is expressed as log_₂_-transformed ChIP-seq signal relative to the IgG control. Individual lines represent biological replicates, and dashed vertical lines indicate the TSS. (**E**) Relationship between the size and enrichment of individual histone modification and H2A.Z domains. Each dot represents an enriched domain, and colored lines indicate the fitted trends for the respective chromatin features. Domain size is displayed on a log₁₀ scale.

First, we evaluated the quality of our ChIP-seq datasets and observed comparable numbers of enriched domains across biological replicates along with high FRiP scores collectively indicating high-quality ChIP-seq data (Figure 1B, C, and Supplementary Figure S1A, B, and Supplementary Table S1). We identified approximately 25,000 H3K9ac domains, 18,000 H3K27ac domains, 16,000 H3K4me3 domains, 9,000 H3K27me3 domains, and 28,000 H2A.Z-enriched domains (Figure 1B, and Supplementary Table S1). Assignment of individual domains to genes revealed comparable proportions of gene-associated domains for H3K9ac, H3K27ac, H3K27me3, and H2A.Z (70-75%), whereas approximately 90% of H3K4me3 domains could be assigned to genes (Supplementary Figure S1C). These findings indicate that most identified domains are associated with genes and their proximal regulatory regions, with only a smaller fraction located in intergenic regions (Supplementary Figure S1C). Of the approximately 26,347 annotated genes in the *Catharanthus* Cro_3 genome assembly (Li *et al*., 2023), 84% exhibited H2A.Z occupancy, 62-79% were associated with the active histone marks H3K9ac, H3K27ac, and H3K4me3, and 28% were marked by H3K27me3 (Supplementary Figure S1D). Only 15% of all annotated genes lacked detectable enrichment of any of the five profiled chromatin features, whereas the remaining 85% exhibited at least one (Supplementary Figure S1D, E). The most prevalent combination was H2A.Z together with all three active histone marks, accounting for 45.8% of all genes (Supplementary Figure S1E). Notably, 13.4% of genes exhibited enrichment of all five chromatin features (Supplementary Figure S1E), revealing a substantial fraction of the genome characterized by the coexistence of active and repressive histone marks at the gene level.

All tested histone modifications and H2A.Z displayed maximal enrichment slightly downstream of the transcription start site (TSS) (Figure 1D). Especially the active histone modifications H3K9ac, H3K27ac, and H3K4me3 showed a sharp enrichment downstream of the TSS, likely reflecting their preferential deposition at the +1 nucleosome (Figure 1D). In contrast, H3K27me3 exhibited a broader distribution across gene bodies and their flanking regulatory regions, consistent with the presence of large H3K27me3 domains spanning multiple neighboring genes (Figure 1D), as previously described in other plant species (Lu et al., 2011; Yu *et al*., 2016). H2A.Z also exhibited a broader enrichment around the TSS but showed more pronounced enrichment throughout gene bodies compared with active histone modifications such as H3K4me3 (Figure 1D). Next, we analyzed the relationship between domain size and enrichment strength for each chromatin mark. For the active histone modifications H3K9ac, H3K27ac, and H3K4me3, smaller domains generally exhibited stronger enrichment, with enrichment levels decreasing as domain size increased (Figure 1E). H2A.Z displayed a similar overall trend. In contrast, H3K27me3 exhibited a distinct relationship, with larger domains displaying increased enrichment relative to intermediate-sized domains (Figure 1E). These contrasting relationships emphasize distinct organizational principles underlying active and repressive chromatin, with H3K27me3 forming extensive domains that retain substantial enrichment over large genomic distances (Figure 1E). Together, our findings reveal a highly structured chromatin landscape at most *Catharanthus* genes, characterized by distinct patterns of histone modification and H2A.Z enrichment, and establish a comprehensive epigenomic framework for investigating chromatin-based gene regulation in this medicinal plant.

### Chromatin states define the spatial organization of the leaf epigenome

To gain insights into the combinatorial and spatial organization of the *Catharanthus* epigenome, we integrated the genome-wide occupancy profiles of the four histone modifications and H2A.Z using ChromHMM (Ernst and Kellis, 2012). We established a ten-state chromatin model that captured distinct combinations of histone modifications and histone variant occupancy, ranging from H3K27me3-enriched repressive chromatin (E1, E2) to highly active chromatin characterized by the presence of multiple active marks (E9) (Figure 2A). Particularly striking was the presence of several distinct chromatin states characterized by H2A.Z occupancy, either alone or in combination with active or repressive histone modifications, highlighting the diverse chromatin environments in which H2A.Z can reside (Figure 2A). Integration of the chromatin state annotation with our RNA-seq data revealed distinct transcriptional activities associated with individual chromatin states (Figure 2B, and Supplementary Table S2). Genes associated with H3K27me3-dominated (E1 and E2) and unmarked (E10) chromatin states exhibited the lowest transcript levels, whereas those associated with histone acetylation and other active chromatin features generally displayed higher transcriptional activity (Figure 2B). Interestingly, genes associated with the H2A.Z-low state (E8) exhibited considerably higher transcript levels than those associated with the H2A.Z-high state (E7) (Figure 2B). Furthermore, genes associated with state E3, characterized by the coexistence of active and repressive histone modifications, exhibited considerable heterogeneity in transcriptional activity (Figure 2B).

**Figure 2.**
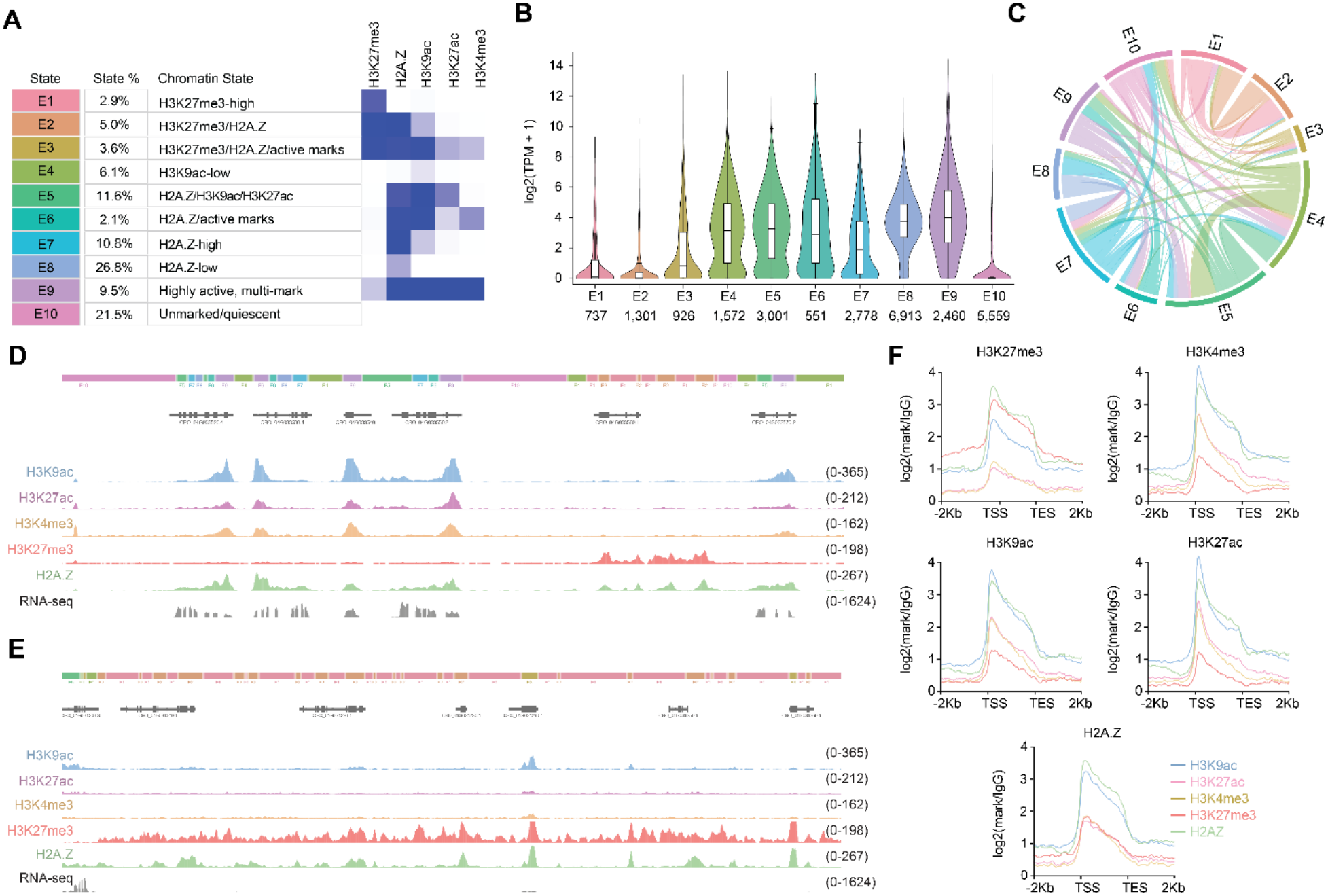
Chromatin state composition, transcriptional activity, and spatial organization of the *Catharanthus roseus* epigenome. (**A**) Chromatin state annotation of the *Catharanthus roseus* genome based on the genome-wide distribution of four histone modifications (H3K9ac, H3K27ac, H3K4me3, and H3K27me3) and the histone variant H2A.Z using ChromHMM. Ten chromatin states (E1–E10) were identified and classified according to their chromatin feature composition. The percentage of genes occupied by each chromatin state is indicated. Color intensity represents the emission probability of each chromatin feature. (**B**) Distribution of transcript levels of genes associated with each of the ten chromatin states. Transcript levels are expressed as log_₂_(TPM + 1). Violin plots illustrate the distribution of transcript levels, with embedded boxplots indicating the median and interquartile range. The number of genes associated with each chromatin state is indicated below the corresponding violin plot. (**C**) Circos plot illustrates the frequency of transitions between neighboring chromatin states across the *C. roseus* genome. The width of the connecting ribbons reflects the relative frequency of transitions between individual chromatin states. Colors correspond to the chromatin states defined in (**A**). (**D**) Representative genome browser snapshot shows the spatial organization of active and repressive chromatin states and their association with transcriptional activity. Gene models are displayed above the ChIP-seq tracks, and signal ranges are indicated on the right. The IgG control track is shown in gray. (**E**) Genome browser snapshot of an exceptionally large H3K27me3-enriched domain encompassing multiple neighboring genes, illustrating the establishment of an extended repressive chromatin environment. Tracks are displayed as described in (**D**). (**F**) Metagene profiles illustrates the reciprocal enrichment of the four histone modifications and H2A.Z across the 1,000 genes exhibiting the highest enrichment levels of each respective chromatin feature. The chromatin feature used for gene selection is indicated above each plot. Average ChIP-seq enrichment relative to the IgG control is shown across scaled gene bodies and their 2-kb upstream and downstream flanking regions. TSS, transcription start site; TES, transcription end site.

To gain insight into the spatial organization of the *Catharanthus* epigenome, we next tested how individual chromatin states are associated with one another along the genome (Figure 2C). Interestingly, chromatin states sharing similar epigenetic features frequently occurred adjacent to one another. For instance, the H3K27me3-enriched states E1 and E2 exhibited a pronounced spatial association, whereas the highly active multi-mark state E9 was frequently flanked by chromatin states characterized by histone acetylation and/or H2A.Z occupancy (Figure 2C-E). Similarly, the two predominantly H2A.Z-associated states E7 and E8 showed a strong spatial association (Figure 2C). These observations suggest that distinct chromatin states collectively constitute larger chromatin environments with shared epigenetic characteristics, yet varying in their local histone modification and histone variant composition.

Given the broad genomic distribution of H3K27me3 (Figure 1E, 2E), we next sought to determine the genomic extent of repressive chromatin environments in *Catharanthus*. Particularly striking was the presence of very large H3K27me3 domains, with the largest spanning approximately 180 kb (Figure 2E). To better contextualize this observation, we reanalyzed publicly available H3K27me3 ChIP-seq datasets from *Arabidopsis*, tomato, and soybean (Zander et al., 2019; An et al., 2024; Fang et al., 2026). Despite considerable differences in genome size, the H3K27me3 domain length distributions of *Catharanthus* and *Arabidopsis* were remarkably similar, with both species exhibiting a median domain length of 2.4 kb (Supplementary Figure S2A, B). In contrast, H3K27me3 domains were generally larger in tomato and soybean, with median domain lengths of 4.8 kb and 3.6 kb, respectively (Supplementary Figure S2A, B). Despite its relatively small median domain length, *Catharanthus* harbored three exceptionally large H3K27me3 domains exceeding 100 kb, compared with only one in tomato and none in *Arabidopsis* or soybean (Figure 2E, and Supplementary Figure S2C, D). Nevertheless, extended H3K27me3 domains encompassing multiple neighboring genes were observed in all four species, including the previously characterized thalianol BGC in *Arabidopsis* (Supplementary Figure S2D). Together, these observations suggest that the establishment of extended repressive chromatin environments encompassing multiple genes represents a shared feature of flowering plant epigenomes, although their size and frequency vary among species.

Both our histone mark-to-gene assignment and chromatin state analyses revealed that the repressive mark H3K27me3 rarely occurred in isolation but was frequently associated with H2A.Z and, more surprisingly, with various active histone modifications (Figure 2A, and Supplementary Table S1). Chromatin state E3, for instance, was characterized by enrichment of all four histone modifications and H2A.Z, indicating that features of active and repressive chromatin environments are not strictly mutually exclusive at the genomic level (Figure 2A). To investigate these associations in greater detail, we examined the reciprocal enrichment of the four histone modifications and H2A.Z by focusing on the 1,000 genes exhibiting the highest enrichment levels of each respective chromatin feature (Figure 2F). Consistent with our chromatin state analysis, the three active histone modifications showed pronounced co-enrichment (Figure 2F). H2A.Z was enriched across all five gene sets, consistent with its widespread occupancy throughout the *Catharanthus* genome (Figure 2F). Interestingly, genes exhibiting the highest levels of H3K27me3 also displayed appreciable enrichment of active histone modifications, particularly H3K9ac (Figure 2F). This observed co-enrichment of histone modifications associated with opposing transcriptional activities, including the classical combination of H3K4me3 and H3K27me3, raises the possibility of bivalent chromatin in *Catharanthus*. However, whether these overlapping chromatin signatures reflect genuine chromatin bivalency, cell-type-specific differences in chromatin organization within the analyzed leaf tissue, or a combination of both remains to be determined.

### Chromatin state at MIA BGCs

The medicinal value of *Catharanthus roseus* largely arises from its ability to produce a diverse range of MIAs, including the anticancer compounds vinblastine and vincristine (van Der Heijden et al., 2004). Over the past decade, our understanding of the genetic architecture of the MIA biosynthetic pathway and its transcriptional regulation has expanded but remains incomplete. The currently identified core MIA gene network comprises biosynthetic enzymes, transporters, and transcription factors (TFs) (Li et al., 2023, Li et al., 2025). Notably, a substantial proportion of MIA-associated genes are physically organized into genomic clusters. Here, we distinguish between BGCs comprising at least three or more physically linked pathway-associated genes, including biosynthetic enzymes and associated transport or regulatory genes, small biosynthetic gene clusters consisting of two biosynthetic genes, and TF clusters (Li et al., 2023).

To systematically characterize the chromatin landscape underlying MIA biosynthesis and its transcriptional regulation, we first compiled a comprehensive set of 84 clustered and non-clustered MIA-associated genes representing distinct stages and branches of the MIA biosynthetic pathway (Supplementary Table S3). This gene set encompasses seven BGCs, including the *STR* (*Strictosidine Synthase*) and reserpine BGCs, two small biosynthetic gene clusters associated with *IS* (*Iridoid Synthase*) and *T16H2* (*Tabersonine 16-Hydroxylase 2*) and two TF clusters comprising *ORCA* (*OCTADECANOID-DERIVATIVE RESPONSIVE CATHARANTHUS AP2-DOMAIN*) and *BIS* (*bHLH IRIDOID SYNTHESIS*) TFs (Supplementary Table S3). In addition, we included 29 non-clustered biosynthetic genes, such as geissoschizine oxidase (*GO*), and 12 non-clustered TF genes, including *MYC2* (Supplementary Table S3).

Next, we measured the levels of each of the four histone modifications and H2A.Z across the gene bodies of all MIA-associated genes. Most biosynthetic genes, including those organized into BGCs, displayed a permissive chromatin environment characterized by high levels of H3K9ac, H3K27ac, and H3K4me3, typically forming pronounced peaks around their TSSs (Figure 3A, and Supplementary Figure S3A-C). Examples include the *GS* (*Geissoschizine Synthase*) and *iridoid synthase* clusters, which showed predominantly active histone marks (Supplementary Figure S3A-F). In stark contrast, the MAT-TAT-DAT (*Minovincinine-19-hydroxy-O-Acetyltransferase/Tabersonine derivative 19-O-Acetyltransferase/ Deacetylvindoline O-Acetyltransferase*) cluster was embedded within an extensive H3K27me3 domain spanning approximately 100 kb, with virtually no active histone modifications detected at any of the three biosynthetic genes (Figure 3B-D). The distribution of H2A.Z was particularly striking within this extended repressive chromatin domain, with distinct H2A.Z enrichment delineating individual genes, thereby highlighting its role in genic indexing (Figure 3B). Interestingly, despite comparably high levels of H3K27me3 across the gene bodies of *MAT*, *DAT*, and *TAT*, their transcriptional activities differed considerably (Figure 3B-D). Whereas *MAT* and *TAT* exhibited low to undetectable transcript levels, *DAT* was expressed at substantially higher levels despite its pronounced H3K27me3 enrichment (Figure 3B-D). A more complex chromatin landscape was observed at the *STR* cluster, which was characterized by the presence of active histone modifications at all three MIA pathway genes, *STR*, *TDC*, and *SLTr* (Figure 3E-G). However, *TDC*, located in the center of the cluster, additionally exhibited substantial H3K27me3 enrichment, whereas the levels of this repressive histone modification were low at its neighboring genes, *STR* and *SLTr* (Figure 3E-G). On the transcriptional level, all three *STR* BGC genes were expressed at comparable levels (Figure 3G). Among the individual MIA biosynthetic genes, we also identified several genes exhibiting both active and repressive chromatin marks, including the *GO* (*Geissoschizine Oxidase*) gene (Supplementary Figure S3G-I). Together, these observations reveal a predominantly active chromatin landscape across MIA biosynthetic genes, with notable exceptions displaying repressive or a combination of active and repressive histone modifications. Moreover, the considerable heterogeneity in chromatin organization both between and within individual MIA BGCs suggests that the physical clustering of biosynthetic genes does not necessarily entail uniform chromatin-based regulation.

**Figure 3.**
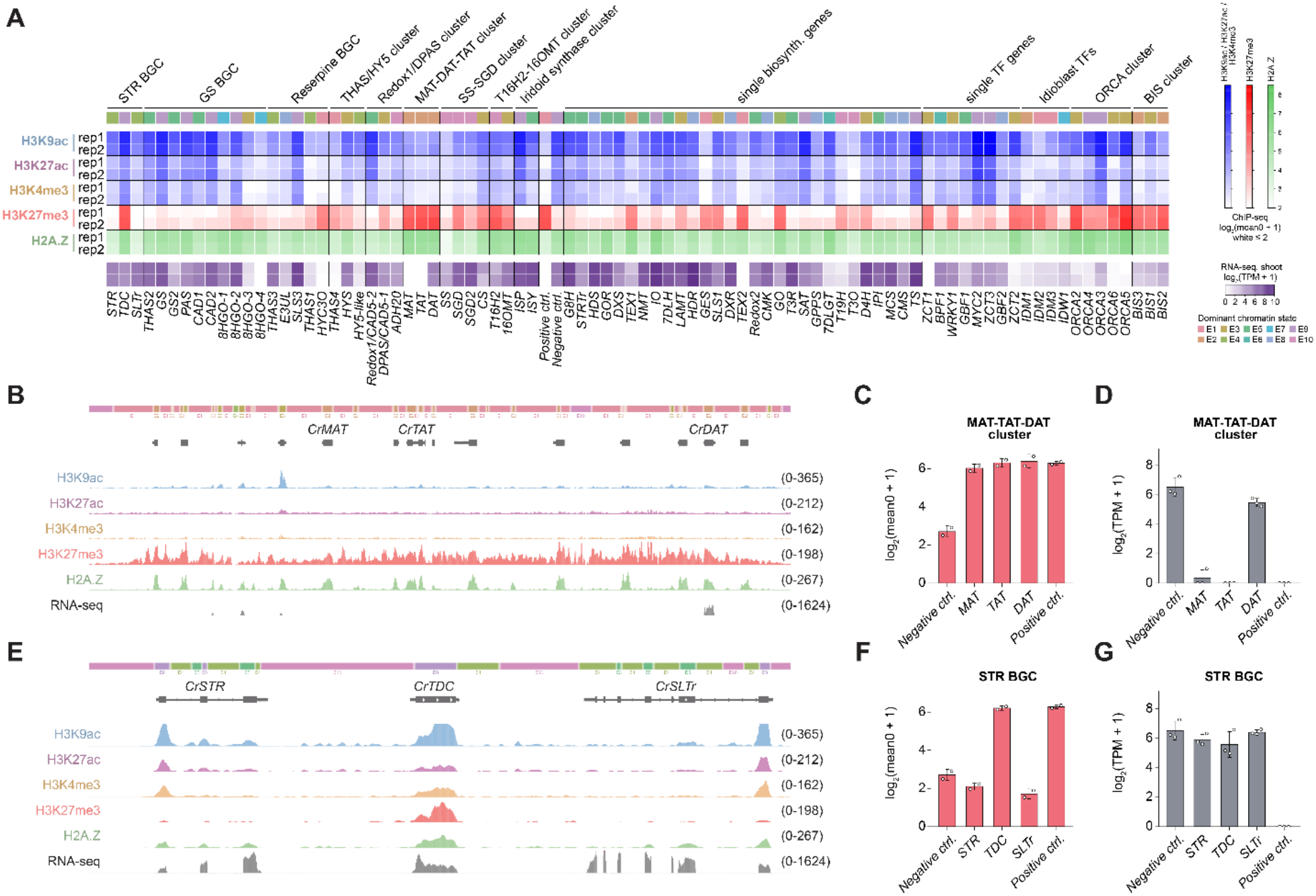
Chromatin landscapes of monoterpenoid indole alkaloid (MIA) biosynthetic and regulatory genes in *Catharanthus roseus*. (**A**) Heatmap shows the enrichment of four histone modifications (H3K9ac, H3K27ac, H3K4me3, and H3K27me3), the histone variant H2A.Z, and transcript levels of genes involved in MIA biosynthesis and its transcriptional regulation. Genes are grouped according to their organization into BGCs, individual biosynthetic genes, and clustered or non-clustered TF genes. The dominant chromatin state of each gene, as defined in Figure 2A, is indicated above the heatmap. ChIP-seq enrichment is displayed as log_₂_(mean + 1), with values ≤2 shown in white. Transcript levels are displayed as log_₂_(TPM + 1). Individual biological replicates are shown. Two representative genes with low and high H3K27me3 enrichment serve as negative and positive controls, respectively. (**B**) Genome browser view of the *MAT-TAT-DAT* cluster, illustrating its extensive H3K27me3-enriched chromatin environment. ChromHMM-defined chromatin states and gene models are displayed above the ChIP-seq and RNA-seq tracks. (**C**, **D**) Quantification of gene-body H3K27me3 abundance (**C**) and transcript levels (**D**) of the *MAT-TAT-DAT* cluster genes alongside positive and negative controls for H3K27me3 enrichment. (**E**) Genome browser view of the *STR* BGC, illustrating the distinct chromatin environments of *STR*, *TDC*, and *SLTr*. (**F**, **G**) Quantification of gene-body H3K27me3 abundance (**F**) and transcript levels (**G**) of the *STR* BGC genes alongside positive and negative controls. H3K27me3 abundance is expressed as log_₂_(mean0 + 1), and transcript levels are expressed as log_₂_(TPM + 1). Individual dots represent biological replicates. In (**C**), (**D**), (**F**), and (**G**), bars represent mean values ± standard deviation (SD).

### H3K27me3 enrichment characterizes MIA TF gene clusters

The transcription of MIA biosynthetic genes is orchestrated by a diverse set of TFs. Among the best-characterized MIA regulators are MYC2 and members of the ORCA and BIS TF families, which integrate jasmonate signaling into the transcriptional regulation of MIA biosynthesis (Zhang et al., 2011; Van Moerkercke et al., 2015; Van Moerkercke et al., 2016; Patra et al., 2018; Schweizer et al., 2018; Singh et al., 2020; Colinas et al., 2021). These TFs primarily regulate genes involved in the early and intermediate steps of the pathway, extending to catharanthine synthase, which catalyzes the formation of a distinct alkaloid scaffold (Li et al., 2025, Li et al., 2026). More recently *IDM* (*IDIOBLAST MYBs*) *TFs* have been identified as idioblast-specific TFs regulating the later stages of MIA biosynthesis (Li et al., 2025, Li et al., 2026). In total we included 20 TF genes in our analysis, approximately half are organized into gene clusters, including the five *ORCA* (*ORCA2-6*) genes and three *BIS* (*BIS1-3*) genes. Although not all members of these clusters have been demonstrated to contribute equally to MIA biosynthesis, we included all of them in our analysis.

The most striking feature shared by both TF clusters was the pronounced enrichment of H3K27me3 across all clustered TF genes (Figure 4A-F). The *ORCA* gene cluster comprises five *ORCA* genes organized into two subclusters: one containing *ORCA2* and *ORCA6* and the other comprising *ORCA3*, *ORCA4*, and *ORCA5* (Figure 4A). Previous studies have reported low *ORCA* transcript levels in mature leaves (Li *et al*., 2023), which is consistent with our RNA-seq data showing very low expression of *ORCA4*, *ORCA5*, ORCA2, and *ORCA6* and moderate expression of *ORCA3* (Figure 4B, C). The generally low transcript abundance correlated with substantial H3K27me3 enrichment across all five *ORCA* genes (Figure 4B). For comparison, we also included two representative genes: one with low H3K27me3 enrichment and high transcript levels, and another with high H3K27me3 enrichment and no detectable expression (Figure 4B, C). *ORCA* genes displayed a pronounced H3K27me3 peak within their intronless gene bodies, with enrichment extending into the surrounding regions and forming continuous H3K27me3 domains encompassing *ORCA2* and *ORCA6*, as well as *ORCA3* and *ORCA5* (Figure 4A). Interestingly, all five *ORCA* genes also exhibited enrichment of all three active histone modifications (Figure 4A), suggesting a complex chromatin environment in which activating and repressive histone marks coexist, potentially reflecting multiple layers of transcriptional regulation.

**Figure 4.**
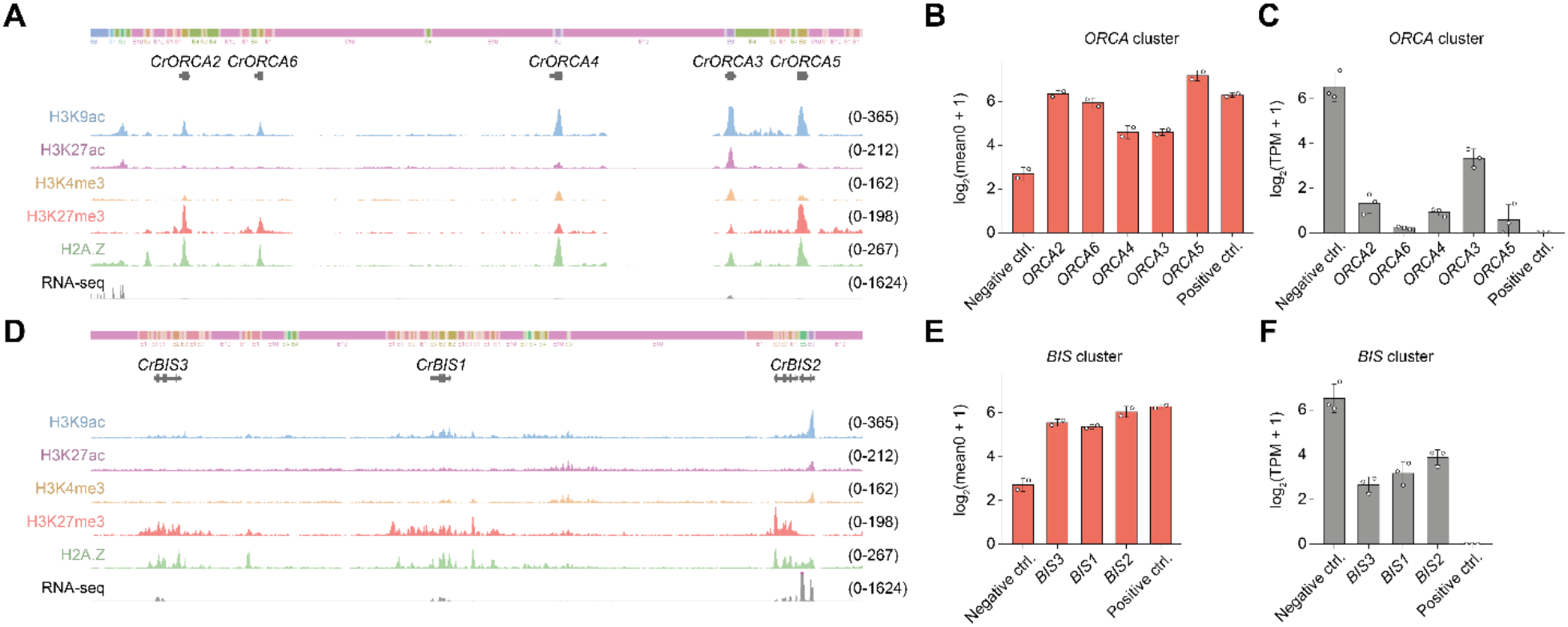
H3K27me3-enriched chromatin environments of clustered MIA TFs in *Catharanthus roseus*. (**A**) Genome browser view of the *ORCA* cluster, comprising five *ORCA* genes, showing the genomic distribution of four histone modifications (H3K9ac, H3K27ac, H3K4me3, and H3K27me3), the histone variant H2A.Z, and RNA-seq signals in leaves. ChromHMM-defined chromatin states and gene models are displayed above the ChIP-seq and RNA-seq tracks. (**B**, **C**) Quantification of gene-body H3K27me3 abundance (**B**) and transcript levels (**C**) of individual *ORCA* genes alongside positive and negative controls for H3K27me3 enrichment. (**D**) Genome browser view of the *BIS* cluster, comprising three *BIS* genes, illustrating the presence of H3K27me3-enriched domains at all three genes. (**E**, **F**) Quantification of gene-body H3K27me3 abundance (**E**) and transcript levels (**F**) of individual *BIS* genes alongside positive and negative controls. Gene-body H3K27me3 abundance was quantified from the TSS to the TES and is expressed as log_₂_(mean0 + 1). Transcript levels are shown as log_₂_(TPM + 1). Individual dots represent biological replicates. In (**B**), (**C**), (**E**), and (**F**), bars represent mean values ± standard deviation (SD).

We observed a similar H3K27me3 pattern at the *BIS*, with all clustered genes displaying H3K27me3 domains encompassing their upstream regulatory regions, gene bodies, and 3’ downstream regions (Figure 4D). However, although the H3K27me3 were comparable to those of *ORCA* genes *BIS* genes exhibited an overall moderate transcript level, exceeding those of the expressed *ORCA* genes (Figure 4A-F). Whether the detected transcripts originate from cells in which these genes are also enriched in H3K27me3 remains unclear. Previous single-cell RNA-seq analyses revealed that *BIS1/2/3* show cell-type specific gene expression and are predominantly expressed in IPAP cells (Li et al., 2023, Li et al., 2025)

Other interesting examples are the non-clustered IDM and ZCT (zinc finger *Catharanthus* transcription factor) TFs. Like *ORCA* and *BIS* genes, *IDM1 and IDM2* genes exhibited high levels of H3K27me3, potentially contributing to their low transcript levels (Supplementary Figure S4A-C). Three members of the ZCT family (ZCT1, ZCT2, and ZCT3) regulate the MIA pathway (Goklany et al., 2013; Traverse et al., 2024). Despite their evolutionary relatedness, the three *ZCT* genes are also not physically clustered but reside on different chromosomes and exhibit distinct chromatin signatures. While *ZCT1* and *ZCT2* displayed moderate levels of both active histone modifications and H3K27me3, *ZCT3* was characterized by high levels of active histone modifications and low levels of H3K27me3 (Supplementary Figure S4D-F). A similarly permissive chromatin environment was observed at *MYC2* (Supplementary Figure S4D-F), which integrates jasmonate signaling into the MIA regulatory network by directly controlling *ORCA* gene expression (Zhang, Hedhili, Montiel, Zhang, Chatel, Pre, Gantet and Memelink, 2011). Together, these observations reveal considerable diversity in the chromatin signatures of MIA regulatory genes, even among closely related TFs, and raise the possibility that PRC2-mediated repression via H3K27me3 contributes to restricting their expression to specific cell types.

## DISCUSSION

Little is known about the chromatin organization of medicinal plants, despite their remarkable capacity to produce specialized metabolites of pharmaceutical importance. To close this knowledge gap, we generated a *Catharanthus* chromatin atlas that revealed distinct chromatin states associated with transcriptional activity and repression and provided new insights into the chromatin organization of genes involved in MIA biosynthesis. Despite the evolutionary distance between *Catharanthus* and previously characterized plant species, the genome-wide distribution of the profiled histone modifications revealed several conserved features of plant chromatin organization. The active histone modifications H3K4me3, H3K9ac, and H3K27ac were predominantly enriched around TSSs and the +1 nucleosome, whereas H3K27me3 exhibited a broader distribution extending across gene bodies and adjacent regulatory regions. These patterns are consistent with chromatin landscapes previously described in *Arabidopsis* and several crop species, suggesting that the fundamental organization of active and repressive chromatin domains is broadly conserved across flowering plants. Nevertheless, our analyses also revealed substantial variation in the genomic organization of individual chromatin domains. Particularly striking was the presence of exceptionally large H3K27me3 domains spanning multiple neighboring genes, some exceeding 100 kb in length. The largest domain identified in *Catharanthus roseus* extended approximately 180 kb. Our comparative analysis of publicly available H3K27me3 ChIP-seq datasets from *Arabidopsis*, soybean, and tomato revealed that only tomato shows one domain of comparable size. This finding is particularly remarkable given that the *Catharanthus* genome (∼572 Mb) is smaller than those of tomato and soybean. We do not anticipate that the exceptional size of these domains requires distinct mechanisms for their establishment or removal by PRC2 and H3K27me3 demethylases, respectively. Nevertheless, it would be intriguing to determine the developmental stages, tissues, or environmental conditions under which these extensive H3K27me3 domains are dynamically established or erased.

One of the most distinctive features of *Catharanthus* is its ability to synthesize a diverse range of MIAs (van Der Heijden et al., 2004). In total, we included 84 MIA pathway components in our analyses, approximately half of which are encoded by genes organized into clusters. Our leaf-level chromatin atlas enabled us to systematically characterize the chromatin environments of these genes for the first time. We found that the majority of MIA biosynthetic genes, including those organized into BGCs, were predominantly decorated with active histone modifications. Interestingly, some BGCs also contained genes exhibiting both active histone modifications and the repressive mark H3K27me3, as exemplified by *TDC* within the STR cluster. A striking exception to the predominantly active chromatin landscape of MIA BGCs was the *MAT-TAT-DAT* cluster, which was embedded within an exceptionally large H3K27me3 domain. Intriguingly, despite substantial H3K27me3 enrichment, *DAT* remained transcriptionally active. Given that *MAT* and *TAT* have previously been reported to be preferentially expressed in roots (Li *et al*., 2023), it is conceivable that H3K27me3-mediated repression contributes to restricting its transcriptional activity in shoots. However, *DAT* is expressed in leaves despite strong H3K27me3 enrichment at the locus. Previously published Hi-C data placed *DAT* in a distinct topologically associating domain (TAD) from *MAT* and *TAT* (Li et al., 2023). Whether this difference in three-dimensional chromatin organization contributes to their distinct expression patterns remains an open question. A similar PRC2-mediated repression mechanism has been described for the thalianol biosynthetic gene cluster in *Arabidopsis*, where extensive repression in shoots is alleviated in roots, allowing tissue-specific activation of the cluster (Yu *et al*., 2016). Collectively, these observations suggest that PRC2-mediated repression may represent a shared regulatory mechanism contributing to the tissue-specific expression of plant BGCs.

This was further supported by our most intriguing observations showing the presence of extensive H3K27me3 domains across the major MIA-associated TF gene clusters, particularly the *ORCA* and *BIS* clusters. A prominent example is the *ORCA* cluster, one of the best-characterized TF gene clusters in *Catharanthus*, whose transcriptional activity is tightly linked to jasmonate signaling. All *ORCA* genes showed extensive H3K27me3 domains and only *ORCA3* exhibited moderate levels of detectable expression. Our findings are for the most part in line with recent single-cell RNA-seq analyses which identified the gene regulatory networks governing cell-type-specific MIA biosynthesis in *Catharanthus roseus* (Li et al., 2023, Li et al., 2025). These studies revealed that *ORCA2*, *ORCA3*, *ORCA5*, and *ORCA6* exhibit very low expression across all identified cell clusters, whereas *ORCA4* expression is restricted to a small subset of cells within an epidermis-associated module (Li et al., 2023, Li et al., 2025).

Similarly, the *BIS* gene cluster exhibited substantial H3K27me3 enrichment, although transcript levels were considerably higher than those of the *ORCA* genes in our bulk RNA-seq data. Previous studies have shown that *BIS* TFs are expressed in IPAP cells, where they activate genes involved in iridoid biosynthesis. Whether the *BIS* transcripts detected in our bulk RNA-seq data originate exclusively from these cells remains unclear. However, given that IPAP cells constitute only a small fraction of the analyzed leaf tissue, the pronounced H3K27me3 enrichment observed in our bulk ChIP-seq data may predominantly reflect the repressive chromatin environment of *BIS* genes in other leaf cell types.

The presence of H3K27me3 at MIA TFs such as ORCAs and BISs involved in specialized metabolism is particularly interesting in the context of the developmental regulation of MIA biosynthesis. Rather than directly regulating each biosynthetic enzyme gene, chromatin-mediated repression of a relatively small number of transcriptional regulators could potentially influence entire branches of the metabolic pathway. Such a mechanism would provide an additional regulatory layer through which developmental programs and cellular identity could constrain specialized metabolite production. Our observations therefore raise the hypothesis that PRC2-associated repression contributes to the spatial and developmental regulation of MIA biosynthesis by restricting the expression of key transcriptional regulators.

Interestingly, silencing of *LIKE HETEROCHROMATIN PROTEIN 1* (*LHP1*), which encodes an H3K27me3 reader associated with PRC2-mediated gene silencing, results in the upregulation of *TDC, SGD,* and *G10H* in *Catharanthus* (Yang et al., 2026). In *Arabidopsis*, the thalianol and marneral clusters are enriched for H3K27me3, as are the avenacin cluster in oat and the DIMBOA cluster in maize (Yu *et al*., 2016). Moreover, mutations in *CURLY LEAF* (*CLF*), which encodes a major H3K27 methyltransferase of PRC2, result in increased expression of the thalianol and marneral cluster genes, highlighting the contribution of PRC2-mediated repression to BGC regulation (Yu *et al*., 2016). Beyond the plant kingdom, H3K27me3-mediated repression of specialized metabolic gene clusters is also well documented in fungi. In *Fusarium proliferatum* and *Fusarium fujikuroi*, numerous secondary metabolite gene clusters are decorated with H3K27me3, and disruption of the corresponding histone methyltransferase machinery leads to the derepression of secondary metabolism genes (Connolly et al., 2013; Studt-Reinhold et al., 2024). Similarly, the fungal endophyte *Epichloë festucae* employs H3K27me3-associated chromatin regulation to silence secondary metabolite gene clusters (Chujo et al., 2014). Together, these findings suggest that PRC2-mediated repression represents a broadly conserved mechanism for controlling specialized metabolism across plants and fungi. Moreover, we speculate that cell-type-specific removal of H3K27me3 contributes to the spatial regulation of MIA biosynthesis in *Catharanthus*, although the involvement of specific H3K27me3 demethylases remains to be established. From a biotechnological perspective, targeted manipulation of repressive chromatin environments could provide an opportunity to overcome developmental and cell-type-specific constraints on specialized metabolism. For instance, targeted epigenome editing to remove H3K27me3 from key MIA regulatory and biosynthetic genes could enable their activation in cell types or developmental stages in which they are normally repressed. Such an approach could potentially expand the biosynthetic capacity of individual cell types, facilitate the coordinated activation of entire biosynthetic gene clusters, and ultimately enhance the production of pharmaceutically valuable MIAs.

Several MIA TFs and biosynthetic genes also exhibited enrichment of histone modifications typically associated with transcriptional activity besides their H3K27me3 domains. Although such combinations could reflect bivalent chromatin states with both activating and repressive features, their interpretation requires caution. Because our chromatin profiles were generated by PHILO ChIP-seq from bulk leaf tissue, we could not determine whether these marks coexist within the same cells or chromatin fragments and whether the apparent coexistence of opposing histone modifications may arise from differences in chromatin organization among distinct cell populations rather than their simultaneous occurrence on the same nucleosomes or alleles. Although bivalency is frequently proposed, most studies lack high-quality controlled sequential ChIP-seq evidence employing formaldehyde-mediated crosslinking of the primary antibody to magnetic beads to demonstrate the co-occupancy of both histone modifications on the same nucleosome. This distinction is particularly relevant in *Catharanthus*, where specialized cell types contribute differently to metabolic processes. Future cell-type-resolved chromatin profiling or sequential ChIP-seq with bulk tissue will therefore be important for determining whether these loci represent genuinely mixed chromatin states or reflect cellular heterogeneity.

In summary, our study establishes the first comprehensive chromatin atlas of *Catharanthus roseus*, uncovers distinct organizational principles of its chromatin landscape, and highlights a potential role for H3K27me3-mediated repression in the cell-type-specific expression of key transcriptional regulators of MIA biosynthesis. Beyond providing a valuable epigenomic resource for the *Catharanthus* research community, our findings lay the foundation for future investigations into how chromatin-based regulatory mechanisms contribute to the spatial, developmental, and environmental control of specialized metabolism in medicinal plants.

## CONTRIBUTIONS

M.A., L.D. and M.Z. designed the research. M.A., L.D. and M.Z. performed PHILO ChIP-seq and RNA-seq experiments. M.A., L.D., and M.Z. analysed PHILO ChIP-seq and RNA-seq and performed bioinformatics analyses. M.A., L.D. and M.Z. prepared the figures and wrote the manuscript.

## ACKNOWLEDGEMENTS

We thank Themios Chionis, Kevin Malone, Albin Schlab, and Georgina Mendoza for their excellent technical support and assistance with the maintenance of our equipment, growth chambers, and greenhouse facilities.

## SUPPLEMENTARY DATA

### Supplementary Tables

**Supplementary Table S1.** List of identified chromatin domains and associated genes for H3K9ac, H3K27ac, H3K4me3, H3K27me3, and H2A.Z

**Supplementary Table S2.** Quantification of transcript levels in *Catharanthus roseus* leaves.

**Supplementary Table S3.** List of analyzed MIA pathway genes

### Supplementary Figures

**Supplementary Figure S1.**
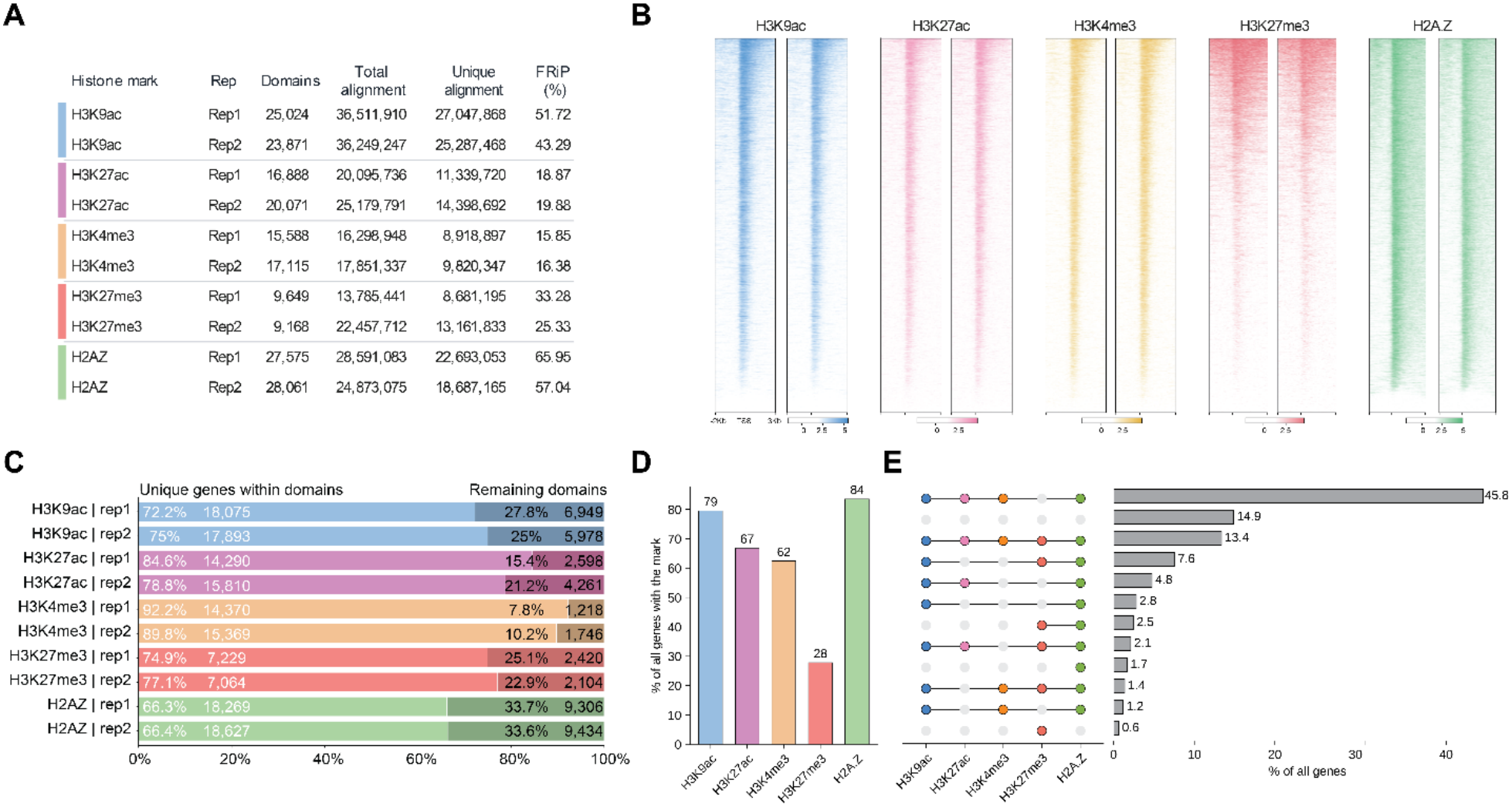
Quality assessment of ChIP-seq datasets and genome-wide distribution of histone modifications and H2A.Z in *Catharanthus roseus*. (A) Summary of ChIP-seq quality metrics for two biological replicates of each of the four histone modifications (H3K9ac, H3K27ac, H3K4me3, and H3K27me3) and the histone variant H2A.Z. The number of identified enriched domains, total and uniquely aligned reads, and fraction of reads in peaks (FRiP) are indicated. (B) Heatmaps shows the enrichment of the four histone modifications and H2A.Z around transcription start sites (TSSs), extending from 2 kb upstream to 3 kb downstream of the TSS. Individual biological replicates are shown side by side. (C) Assignment of enriched chromatin domains to annotated genes for each histone modification and H2A.Z. The absolute numbers and relative proportions of unique genes associated with enriched domains and the remaining domains are indicated for each biological replicate. (D) Percentage of annotated *C. roseus* genes associated with each of the four histone modifications and H2A.Z. (E) UpSet plot illustrates the relative frequency of individual and combinatorial associations of histone modifications and H2A.Z with annotated genes. Colored dots indicate the presence of the respective chromatin feature, whereas gray dots indicate its absence. Connected dots indicate combinations of chromatin features associated with the same gene. Horizontal bars represent the percentage of all annotated genes associated with each combination.

**Supplementary Figure S2.**
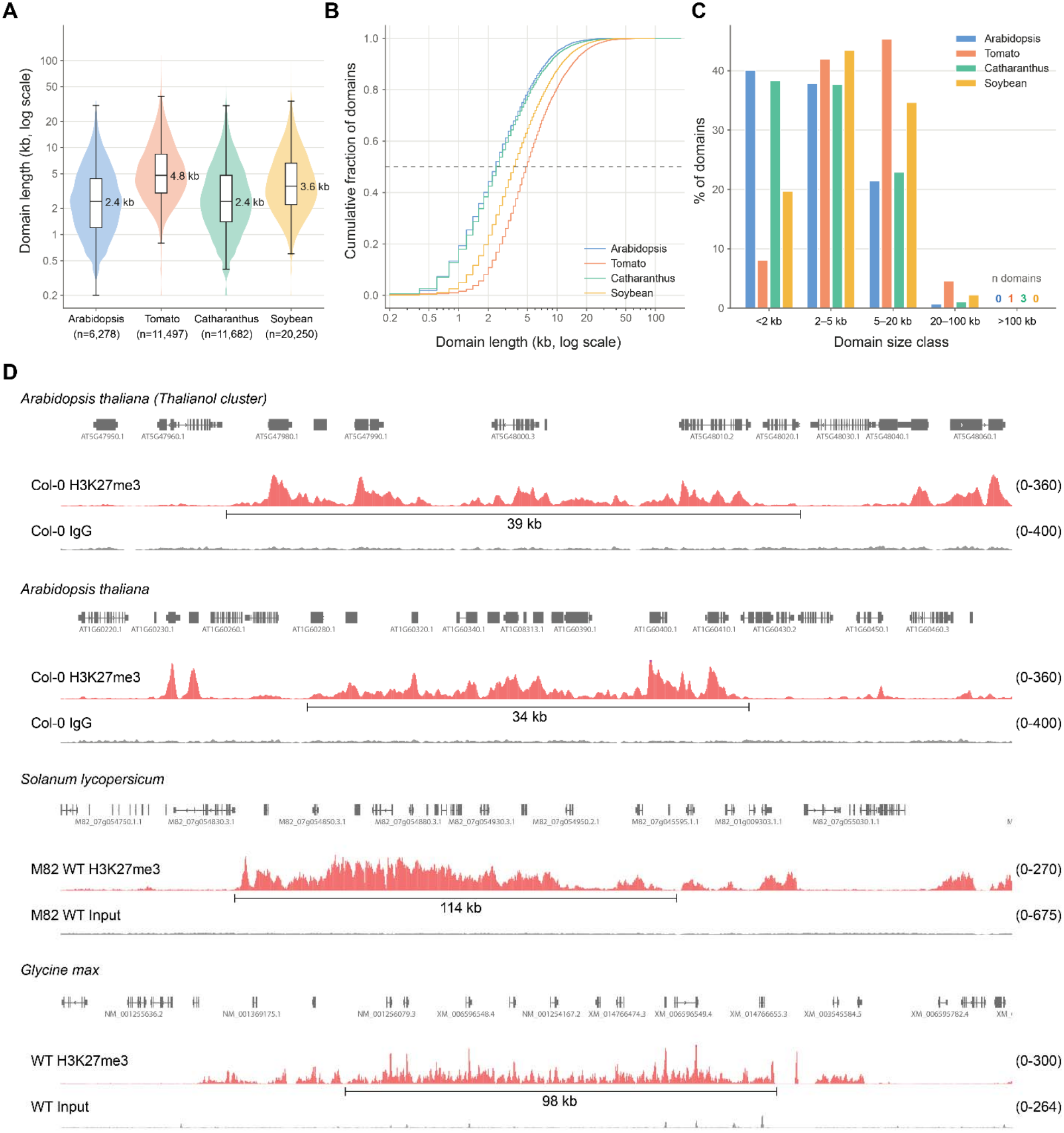
Comparative analysis of H3K27me3 domain architecture across four flowering plant species. (**A**) Distribution of H3K27me3 domain lengths in *Arabidopsis thaliana*, *Solanum lycopersicum* (tomato), *Catharanthus roseus*, and *Glycine max* (soybean). Violin plots illustrate the distribution of domain lengths on a logarithmic scale, with embedded boxplots indicating the median and interquartile range. Median domain lengths are indicated next to the corresponding boxplots, and the total number of identified H3K27me3 domains is indicated below each species. (**B**) Empirical cumulative distribution of H3K27me3 domain lengths across the four species. The horizontal dashed line indicates the 50th percentile of the cumulative distribution. (**C**) Relative frequency of H3K27me3 domains classified into five domain size categories (less than 2 kb, 2–5 kb, 5–20 kb, 20–100 kb, and greater than 100 kb). The absolute number of exceptionally large H3K27me3 domains exceeding 100 kb is indicated for each species. Colors in (**A–C**) correspond to the respective plant species. (**D**) Representative genome browser snapshots illustrate extended H3K27me3 domains encompassing multiple neighboring genes in *A. thaliana*, *S. lycopersicum*, and *G. max*, including the thalianol BGC in *A. thaliana*. Gene models, H3K27me3 ChIP-seq profiles, and corresponding IgG or input control profiles are shown. Horizontal brackets indicate the genomic extent and length of the respective H3K27me3 domains. Signal ranges are indicated on the right of each track.

**Supplementary Figure S3.**
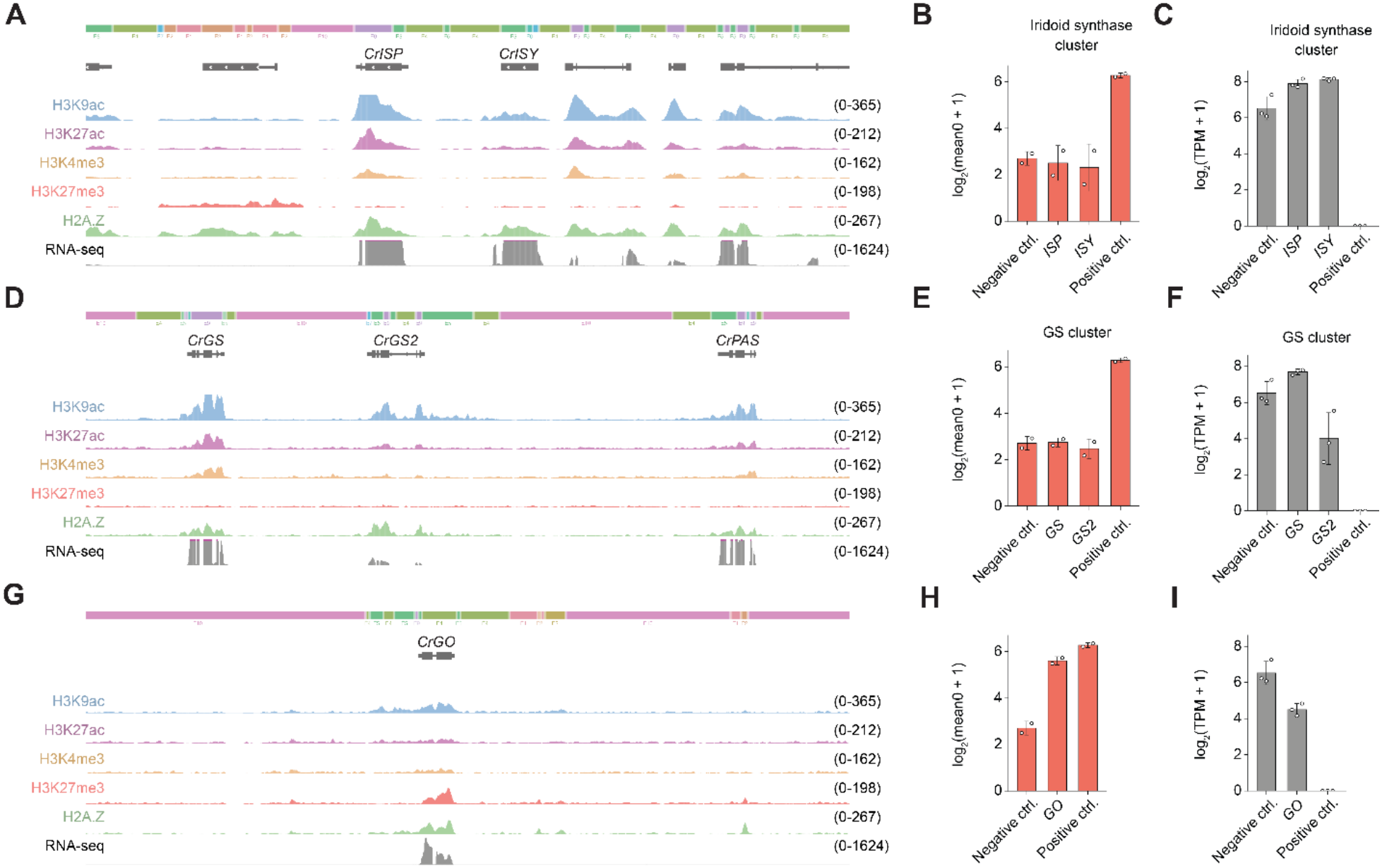
Chromatin organization and transcriptional activity of selected MIA biosynthetic genes in *Catharanthus roseus*. **(A)** Genome browser snapshot of the *iridoid synthase* gene cluster, illustrating the active chromatin environments associated with the *CrISP* and *CrISY* genes. Chromatin state annotations, gene models, ChIP-seq profiles of the four histone modifications (H3K9ac, H3K27ac, H3K4me3, and H3K27me3) and the histone variant H2A.Z, and RNA-seq profiles are shown. **(B, C)** Quantification of H3K27me3 enrichment (**B**) and transcript levels (**C**) of *CrISP* and *CrISY*. **(D)** Representative genome browser snapshot of a region within the *GS* biosynthetic gene cluster encompassing *CrGS*, *CrGS2*, and *CrPAS*, illustrating their predominantly active chromatin environments. **(E, F)** Quantification of H3K27me3 enrichment (**E**) and transcript levels (**F**) of *CrGS* and *CrGS2*. **(G)** Genome browser snapshot of the *geissoschizine oxidase* gene (*CrGO*), illustrating the overlapping enrichment of active and repressive histone modifications. **(H, I)** Quantification of H3K27me3 enrichment (**H**) and transcript levels (**I**) of *CrGO*. Tracks in (**D**) and (**G**) are displayed as described in (**A**). Signal ranges are indicated on the right of each track. In (**B**), (**C**), (**E**), (**F**), (**H**), and (**I**), two representative genes exhibiting low H3K27me3 enrichment and high transcript levels or high H3K27me3 enrichment and no detectable expression serve as negative and positive controls, respectively. Bars represent mean values ± standard deviation (SD), and individual dots represent biological replicates. H3K27me3 enrichment and transcript levels are expressed as log_₂_(mean + 1) and log_₂_(TPM + 1), respectively.

**Supplementary Figure 4.**
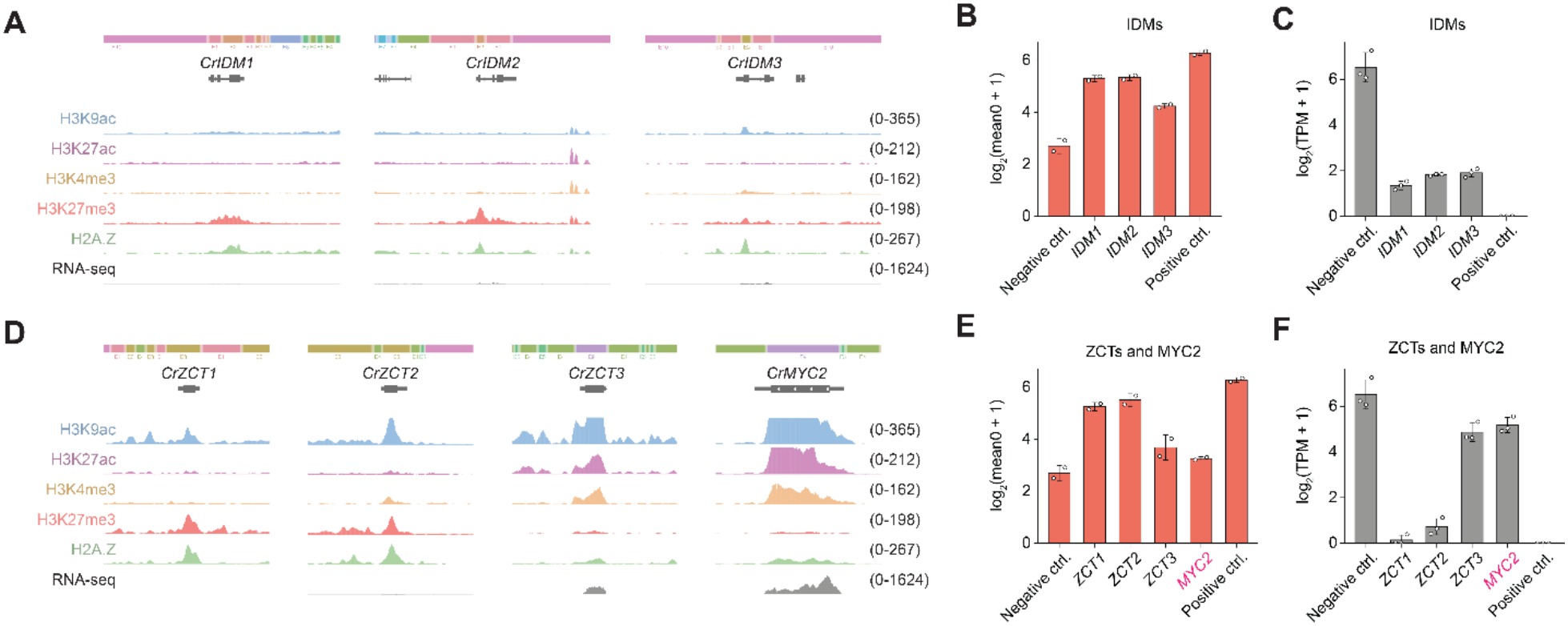
Chromatin landscapes and transcriptional activity of *IDM*, *ZCT*, and *MYC2* TF genes in *Catharanthus roseus*. **(A)** Genome browser snapshots of the *CrIDM1*, *CrIDM2*, and *CrIDM3* genes, illustrating their H3K27me3-associated chromatin environments. Chromatin state annotations, gene models, ChIP-seq profiles of the four histone modifications (H3K9ac, H3K27ac, H3K4me3, and H3K27me3) and the histone variant H2A.Z, and RNA-seq profiles are shown. **(B, C)** Quantification of H3K27me3 enrichment (**B**) and transcript levels (**C**) of the three *IDM* genes. **(D)** Genome browser snapshots of the *CrZCT1*, *CrZCT2*, *CrZCT3*, and *CrMYC2* genes, illustrating the distinct chromatin environments associated with these MIA regulatory genes. Tracks are displayed as described in (**A**). Signal ranges are indicated on the right of each track in (**A**) and (**D**). **(E, F)** Quantification of H3K27me3 enrichment (**E**) and transcript levels (**F**) of the three *ZCT* genes and *MYC2*. In (**B**), (**C**), (**E**), and (**F**), two representative genes exhibiting low H3K27me3 enrichment and high transcript levels or high H3K27me3 enrichment and no detectable expression serve as negative and positive controls, respectively. Bars represent mean values ± standard deviation (SD), and individual dots represent biological replicates. H3K27me3 enrichment and transcript levels are expressed as log_₂_(mean + 1) and log_₂_(TPM + 1), respectively.

## REFERENCES

An, J., Brik Chaouche, R., Pereyra-Bistrain, L.I., Zalzale, H., Wang, Q., Huang, Y., He, X., Dias Lopes, C., Antunez-Sanchez, J., Bergounioux, C., et al. (2024). An atlas of the tomato epigenome reveals that KRYPTONITE shapes TAD-like boundaries through the control of H3K9ac distribution. Proc Natl Acad Sci U S A 121, e2400737121.

Baranasic, D., Hörtenhuber, M., Balwierz, P.J., Zehnder, T., Mukarram, A.K., Nepal, C., Várnai, C., Hadzhiev, Y., Jimenez-Gonzalez, A., Li, N., et al. (2022). Multiomic atlas with functional stratification and developmental dynamics of zebrafish-regulatory elements. Nature Genetics 54, 1037–1050.

Bernstein, B.E., Stamatoyannopoulos, J.A., Costello, J.F., Ren, B., Milosavljevic, A., Meissner, A., Kellis, M., Marra, M.A., Beaudet, A.L., Ecker, J.R., et al. (2010). The NIH Roadmap Epigenomics Mapping Consortium. Nature Biotechnology 28, 1045–1048.

Cahn, J., Regulski, M., Lynn, J., Ernst, E., de Santis Alves, C., Ramakrishnan, S., Chougule, K., Wei, S., Lu, Z., Xu, X., et al. (2024). MaizeCODE reveals bi-directionally expressed enhancers that harbor molecular signatures of maize domestication. Nat Commun 15, 10854.

Cawood, G.L., and Ton, J. (2025). Decoding resilience: ecology, regulation, and evolution of biosynthetic gene clusters. Trends Plant Sci 30, 185–198.

Chen, S.F. (2025). fastp 1.0: An ultra-fast all-round tool for FASTQ data quality control and preprocessing. Imeta 4.

Choudhary, A., Ammari, M., Yoon, H.S., and Zander, M. (2024). High-throughput capture of transcription factor-driven epigenome dynamics using PHILO ChIP-seq. Nucleic Acids Res 52, e105.

Chujo, T., and Scott, B. (2014). Histone H3K9 and H3K27 methylation regulates fungal alkaloid biosynthesis in a fungal endophyte-plant symbiosis. Mol Microbiol 92, 413–434.

Coleman-Derr, D., and Zilberman, D. (2012). Deposition of histone variant H2A.Z within gene bodies regulates responsive genes. PLoS genetics 8, e1002988.

Colinas, M., Pollier, J., Vaneechoutte, D., Malat, D.G., Schweizer, F., De Milde, L., De Clercq, R., Guedes, J.G., Martínez-Cortés, T., Molina-Hidalgo, F.J., et al. (2021). Subfunctionalization of Paralog Transcription Factors Contributes to Regulation of Alkaloid Pathway Branch Choice in. Frontiers in Plant Science 12.

Conneely, L.J., Hurgobin, B., Ng, S., Tamiru-Oli, M., and Lewsey, M.G. (2024). Characterization of the glandular trichome epigenome. Bmc Plant Biology 24.

Connolly, L.R., Smith, K.M., and Freitag, M. (2013). The Histone H3 K27 Methyltransferase KMT6 Regulates Development and Expression of Secondary Metabolite Gene Clusters. Plos Genetics 9.

Davis, C.C., and Choisy, P. (2024). Medicinal plants meet modern biodiversity science. Curr Biol 34, R158–R173.

Deal, R.B., and Henikoff, S. (2011). Histone variants and modifications in plant gene regulation. Current opinion in plant biology 14, 116–122.

Dobin, A., Davis, C.A., Schlesinger, F., Drenkow, J., Zaleski, C., Jha, S., Batut, P., Chaisson, M., and Gingeras, T.R. (2013). STAR: ultrafast universal RNA-seq aligner. Bioinformatics 29, 15–21.

Du, Z., Li, H., Wei, Q., Zhao, X., Wang, C., Zhu, Q., Yi, X., Xu, W., Liu, X.S., Jin, W., et al. (2013). Genome-wide analysis of histone modifications: H3K4me2, H3K4me3, H3K9ac, and H3K27ac in Oryza sativa L. Japonica. Mol Plant 6, 1463–1472.

Ernst, J., and Kellis, M. (2012). ChromHMM: automating chromatin-state discovery and characterization. Nat Methods 9, 215–216.

Fang, X., Ni, W., Sun, J., Yin, J., Wei, X., Liu, M., Zhang, G., Sun, Y., Wang, X., Chen, X., et al. (2026). The H3K27me3 reader GmLHP1 impairs Phytophthora sojae resistance by repressing ethylene precursor accumulation in soybean. New Phytol 252, 1199–1214.

Foroozani, M., Holder, D.H., and Deal, R.B. (2022). Histone Variants in the Specialization of Plant Chromatin. Annual Review of Plant Biology 73, 149–172.

Fu, L.Y., Zhu, T., Zhou, X., Yu, R., He, Z., Zhang, P., Wu, Z., Chen, M., Kaufmann, K., and Chen, D. (2022). ChIP-Hub provides an integrative platform for exploring plant regulome. Nat Commun 13, 3413.

Gerstein, M.B., Lu, Z.J., Van Nostrand, E.L., Cheng, C., Arshinoff, B.I., Liu, T., Yip, K.Y., Robilotto, R., Rechtsteiner, A., Ikegami, K., et al. (2010). Integrative analysis of the Caenorhabditis elegans genome by the modENCODE project. Science 330, 1775–1787.

Goklany, S., Rizvi, N.F., Loring, R.H., Cram, E.J., and Lee-Parsons, C.W.T. (2013). Jasmonate-Dependent Alkaloid Biosynthesis in Hairy Root Cultures Is Correlated with the Relative Expression of and Transcription Factors. Biotechnology Progress 29, 1367–1376.

Hwang, J., Kirshner, J., Deschênes, D.A.R., Richardson, M.B., Fleck, S.J., Mann, S.G.A., Guo, J., Perley, J.O., Shahsavarani, M., Garza-Garcia, J.J.O., et al. (2025). Ancient gene clusters govern the initiation of monoterpenoid indole alkaloid biosynthesis and C3 stereochemistry inversion. Nature Communications 16.

Hunter, J.D. 2007 Matplotlib: A 2D Graphics Environment. Computing in Science & Engineering, 9, 90–95.

An integrated encyclopedia of DNA elements in the human genome. (2012). Nature 489, 57–74.

Kent, W.J., Zweig, A.S., Barber, G., Hinrichs, A.S., and Karolchik, D. (2010). BigWig and BigBed: enabling browsing of large distributed datasets. Bioinformatics 26, 2204–2207.

Lämke, J., and Bäurle, I. (2017). Epigenetic and chromatin-based mechanisms in environmental stress adaptation and stress memory in plants. Genome Biology 18.

Langmead, B. (2010). Aligning short sequencing reads with Bowtie. Current protocols in bioinformatics Chapter 11, Unit 11 17.

Langmead, B., and Salzberg, S.L. (2012). Fast gapped-read alignment with Bowtie 2. Nature methods 9, 357–359.

Le, H., Simmons, C.H., and Zhong, X.H. (2025). Functions and Mechanisms of Histone Modifications in Plants. Annual Review of Plant Biology 76, 551–578.

Li, C., Colinas, M., Wood, J.C., Vaillancourt, B., Hamilton, J.P., Jones, S.L., Caputi, L., O’Connor, S.E., and Buell, C.R. (2025). Cell-type-aware regulatory landscapes governing monoterpene indole alkaloid biosynthesis in the medicinal plant Catharanthus roseus. New Phytol 245, 347–362.

Li, C., Wood, J.C., Vaillancourt, B., Hamilton, J.P., Jones, S.L., Bui, V.H., Dang, T.T., and Buell, C.R. (2026). A cell-type-specific regulon controlling monoterpene indole alkaloid biosynthesis with feedback and feedforward activation loops. New Phytol 249, 945–960.

Li, C., Wood, J.C., Vu, A.H., Hamilton, J.P., Rodriguez Lopez, C.E., Payne, R.M.E., Serna Guerrero, D.A., Gase, K., Yamamoto, K., Vaillancourt, B., et al. (2023). Single-cell multi-omics in the medicinal plant Catharanthus roseus. Nat Chem Biol 19, 1031–1041.

Li, H., Handsaker, B., Wysoker, A., Fennell, T., Ruan, J., Homer, N., Marth, G., Abecasis, G., and Durbin, R. (2009). The Sequence Alignment/Map format and SAMtools. Bioinformatics 25, 2078–2079.

Liu, Z., Cheema, J., Vigouroux, M., Hill, L., Reed, J., Paajanen, P., Yant, L., and Osbourn, A. (2020). Formation and diversification of a paradigm biosynthetic gene cluster in plants. Nat Commun 11, 5354.

Lu, F., Cui, X., Zhang, S., Jenuwein, T., and Cao, X. (2011). Arabidopsis REF6 is a histone H3 lysine 27 demethylase. Nature genetics 43, 715–719.

Nützmann, H.W., Doerr, D., Ramírez-Colmenero, A., Sotelo-Fonseca, J.E., Wegel, E., Di Stefano, M., Wingett, S.W., Fraser, P., Hurst, L., Fernandez-Valverde, S.L., et al. (2020). Active and repressed biosynthetic gene clusters have spatially distinct chromosome states. Proc Natl Acad Sci U S A 117, 13800–13809.

Nützmann, H.W., Huang, A.C., and Osbourn, A. (2016). Plant metabolic clusters - from genetics to genomics. New Phytologist 211, 771–789.

Patra, B., Pattanaik, S., Schluttenhofer, C., and Yuan, L. (2018). A network of jasmonate-responsive bHLH factors modulate monoterpenoid indole alkaloid biosynthesis in. New Phytologist 217, 1566–1581.

Quinlan, A.R., and Hall, I.M. (2010). BEDTools: a flexible suite of utilities for comparing genomic features. Bioinformatics 26, 841–842.

Ramirez, F., Dundar, F., Diehl, S., Gruning, B.A., and Manke, T. (2014). deepTools: a flexible platform for exploring deep-sequencing data. Nucleic acids research 42, W187–191.

Roudier, F., Ahmed, I., Berard, C., Sarazin, A., Mary-Huard, T., Cortijo, S., Bouyer, D., Caillieux, E., Duvernois-Berthet, E., Al-Shikhley, L., et al. (2011). Integrative epigenomic mapping defines four main chromatin states in Arabidopsis. The EMBO journal 30, 1928–1938.

Roy, S., Ernst, J., Kharchenko, P.V., Kheradpour, P., Negre, N., Eaton, M.L., Landolin, J.M., Bristow, C.A., Ma, L.J., Lin, M.F., et al. (2010). Identification of Functional Elements and Regulatory Circuits by modENCODE. Science 330, 1787–1797.

Schweizer, F., Colinas, M., Pollier, J., Van Moerkercke, A., Vanden Bossche, R., de Clercq, R., and Goossens, A. (2018). An engineered combinatorial module of transcription factors boosts production of monoterpenoid indole alkaloids in Catharanthus roseus. Metab Eng 48, 150–162.

Sequeira-Mendes, J., Aragüez, I., Peiró, R., Mendez-Giraldez, R., Zhang, X.Y., Jacobsen, S.E., Bastolla, U., and Gutierrez, C. (2014). The Functional Topography of the Genome Is Organized in a Reduced Number of Linear Motifs of Chromatin States. Plant Cell 26, 2351–2366.

Singh, S.K., Patra, B., Paul, P., Liu, Y.L., Pattanaik, S., and Yuan, L. (2020). Revisiting the ORCA gene cluster that regulates terpenoid indole alkaloid biosynthesis in. Plant Science 293.

Stovner, E.B., and Saetrom, P. (2019). epic2 efficiently finds diffuse domains in ChIP-seq data. Bioinformatics 35, 4392–4393.

Studt-Reinhold, L., Atanasoff-Kardjalieff, A.K., Berger, H., Petersen, C., Bachleitner, S., Sulyok, M., Fischle, A., Humpf, H.U., Kalinina, S., and Sondergaard, T.E. (2024). H3K27me3 is vital for fungal development and secondary metabolite gene silencing, and substitutes for the loss of H3K9me3 in the plant pathogen. Plos Genetics 20.

Traverse, K.K.F., Breselge, S., Trautman, J.G., Dee, A., Wang, J., Childs, K.L., and Lee-Parsons, C.W.T. (2024). Characterization of the ZCTs, a subgroup of Cys2-His2 zinc finger transcription factors regulating alkaloid biosynthesis in Catharanthus roseus. Plant Cell Rep 43, 209.

van Der Heijden, R., Jacobs, D.I., Snoeijer, W., Hallard, D., and Verpoorte, R. (2004). The Catharanthus alkaloids: pharmacognosy and biotechnology. Curr Med Chem 11, 607–628.

Van Moerkercke, A., Steensma, P., Gariboldi, I., Espoz, J., Purnama, P.C., Schweizer, F., Miettinen, K., Vanden Bossche, R., De Clercq, R., Memelink, J., et al. (2016). The basic helix-loop-helix transcription factor BIS2 is essential for monoterpenoid indole alkaloid production in the medicinal plant. Plant Journal 88, 3–12.

Van Moerkercke, A., Steensma, P., Schweizer, F., Pollier, J., Gariboldi, I., Payne, R., Vanden Bossche, R., Miettinen, K., Espoz, J., Purnama, P.C., et al. (2015). The bHLH transcription factor BIS1 controls the iridoid branch of the monoterpenoid indole alkaloid pathway in Catharanthus roseus. Proc Natl Acad Sci U S A 112, 8130–8135.

Xu, Z.P., Wang, G.Y., Wang, Q.Q., Li, X.T., Zhang, G.Y., Qurban, A., Zhang, C., Zhou, Y., Si, H., Hu, L.S., et al. (2023). A near-complete genome assembly of Catharanthus roseus and insights into its vinblastine biosynthesis and high susceptibility to the Huanglongbing pathogen. Plant Communications 4.

Yang, B.R., Ma, W.H., Cheng, J.N., Gao, X.X., and Yu, F. (2026). CrLHP1-CrJAZ1 Module Regulates Monoterpenoid Indole Alkaloid Biosynthesis via JA Signaling in. Genes 17.

Yu, G., Wang, L.G., and He, Q.Y. (2015). ChIPseeker: an R/Bioconductor package for ChIP peak annotation, comparison and visualization. Bioinformatics 31, 2382–2383.

Yu, N., Nutzmann, H.W., MacDonald, J.T., Moore, B., Field, B., Berriri, S., Trick, M., Rosser, S.J., Kumar, S.V., Freemont, P.S., et al. (2016). Delineation of metabolic gene clusters in plant genomes by chromatin signatures. Nucleic Acids Res 44, 2255–2265.

Yue, F., Cheng, Y., Breschi, A., Vierstra, J., Wu, W., Ryba, T., Sandstrom, R., Ma, Z., Davis, C., Pope, B.D., et al. (2014). A comparative encyclopedia of DNA elements in the mouse genome. Nature 515, 355–364.

Zander, M., Willige, B.C., He, Y., Nguyen, T.A., Langford, A.E., Nehring, R., Howell, E., McGrath, R., Bartlett, A., Castanon, R., et al. (2019). Epigenetic silencing of a multifunctional plant stress regulator. eLife 8.

Zhang, H., Hedhili, S., Montiel, G., Zhang, Y., Chatel, G., Pre, M., Gantet, P., and Memelink, J. (2011). The basic helix-loop-helix transcription factor CrMYC2 controls the jasmonate-responsive expression of the ORCA genes that regulate alkaloid biosynthesis in Catharanthus roseus. Plant J 67, 61–71.

Zhao, H., Yang, M., Bishop, J., Teng, Y., Cao, Y., Beall, B.D., Li, S., Liu, T., Fang, Q., Fang, C., et al. (2022). Identification and functional validation of super-enhancers in Arabidopsis thaliana. Proc Natl Acad Sci U S A 119, e2215328119.

